# Sub-Millimeter Subject-Specific TMS Electric-Field Prediction from Few Simulations

**DOI:** 10.64898/2026.12.18.775103

**Authors:** David Luis Schultheiss, Zsolt Turi, Andreas Vlachos, Joschka Boedecker

**Affiliations:** Neurorobotics Lab, Department of Computer Science, University of Freiburg, Freiburg, Germany; Department of Neuroanatomy, Institute of Anatomy and Cell Biology, Faculty of Medicine, University of Freiburg, Freiburg, Germany; Center for Basics in NeuroModulation (NeuroModulBasics), Faculty of Medicine, University of Freiburg, Freiburg, Germany; Center BrainLinks-BrainTools, University of Freiburg, Freiburg, Germany

**Keywords:** Transcranial Magnetic Stimulation, Electric Field Modeling, Reduced-Order Model, Neural Surrogate, Motor Mapping, Closed-Loop Stimulation

## Abstract

Closed-loop TMS mapping evaluates the induced electric (E-)field for many coil placements during a session and needs millimeter accuracy in the mapped region. Finite-element (FEM) simulations take minutes per placement, and published neural surrogates reach relative errors of about 8–25% on unseen subjects. For a fixed head, however, the E-field is a linear function of the primary field of the coil, so a few simulations of a subject should determine the field of all other placements. We quantified this with 1.06 million FEM simulations of coil placements around the motor hand area in 100 head models at 0.7 mm resolution. Without any training, a per-subject linear model fitted to 20 simulations localized the hotspot to within a voxel, and with 50 simulations it closely reproduced the FEM reference (relative error 0.6%, hotspot error 0.12 mm). It extrapolated beyond the simulated region, its leave-one-out error indicated when enough simulations had been run, and it identified near-optimal coil placements for cortical targets. This efficiency reflects the low dimension of the fields: the fields of all placements of a subject are composed of 13–14 basic patterns to within 1%. At a second target (dorsolateral prefrontal cortex, five further subjects), the linear model was as accurate with up to 30 simulations but leveled off at 0.1–0.7% with more, and its error was predicted beforehand from the primary fields alone to within a factor of about 1.5. A network pretrained on 70 other subjects predicted the field of a new subject before any of its simulations (6.2% error), and, used as a prior corrected by the subject’s simulations, it roughly halved the number of simulations needed. Thus, a few dozen simulations suffice for millimeter-accurate subject-specific E-fields in a given target region, and a pretrained network reduces them to a handful where the same target and coil are used across many subjects.

## 1 Introduction

Transcranial magnetic stimulation (TMS) is a non-invasive brain stimulation technique that induces an intracranial electric (E-)field lasting several hundred microseconds and reaching magnitudes of approximately 100–150 V/m in humans [1, 2]. The induced E-field is the primary physical mediator of TMS effects, triggering mechanisms that span molecular and cellular processes, network activity and, ultimately, behavior [3–6]. Accurate E-field estimates are therefore needed across TMS applications, from brain mapping with single pulses to the optimization of repetitive TMS protocols [7–11]. Brain mapping with TMS increasingly relies on E-field models: cortical sites are localized by relating physiological responses to the E-fields of many coil placements [8, 12], and adaptive, closed-loop variants choose the next placement during the session based on E-field estimates [7, 13–15]. Such paradigms explore coil position and orientation jointly [16–18] and must evaluate the E-field for many candidate placements while the experiment runs. At the same time, anatomically informed mapping resolves motor representations at millimeter scale [19]. Closed-loop mapping therefore benefits from E-field estimates that can be computed within milliseconds and that preserve the millimeter-scale spatial features of the reference field in the mapped region.

Finite-element (FEM) solvers such as SimNIBS [2, 20, 21] are the reference for individualized E-fields, but a standard solve takes seconds to minutes per placement [22]. Two families of methods reduce this cost. Fast numerical methods reorganize the FEM computation for repeated solves on one head model: optimized FEM implementations [23], dipole-based stimulation profiles [24], the auxiliary dipole method and its low-rank variants [25, 26], and reduced-order mode expansions that reach 4 ms per placement on a GPU [27]. These methods exploit the structure of the underlying physical problem to accelerate field computation, typically requiring subject-specific precomputation and, depending on the implementation, access to solver-specific operations. In contrast, deep-learning surrogates learn the mapping from anatomy and coil to the E-field from a large set of FEM solutions and predict fields for new subjects without any simulation, in tens to hundreds of milliseconds [28–31]. They take MRI intensities, segmentations or meshes as input and predict a scalar summary [32], the field in slices [33], in a volume around a target [28, 34], in the whole brain [29, 35, 36], or on the cortical surface or gray-matter mesh [30, 31]; related networks predict the optimal coil placement directly [37]. On unseen subjects, their reported relative errors range from about 8% to 25% [29–31], which is small for many purposes but large compared with the millimeter precision that mapping aims for.

Between these two families lies a complementary approach that directly exploits the linearity of the TMS E-field problem. A researcher who prepares a mapping experiment has the subject’s head model and can run a number of FEM simulations of that subject with any pipeline. The physics of TMS suggests that a few of them may suffice. The E-field consists of the primary field, which the coil induces directly and which can be computed in milliseconds from the coil geometry, and a secondary field from charges at tissue boundaries, which requires the simulation. For a fixed head, the total field is a linear function of the primary field: doubling the coil current doubles the field, and the field of a combination of coil placements is the combination of their fields. The field of a new placement can therefore be predicted as a weighted combination of simulated fields, with weights that follow from the primary fields. Such a per-subject linear model needs neither access to the solver nor training on other subjects, and it can in principle reproduce the simulation exactly. How many simulations it needs in a mapping region has, to our knowledge, not been reported, and neural surrogates have not been compared with it. Conversely, a surrogate trained on other subjects might reduce the number of simulations a new subject needs, if it is combined with them rather than replacing them.

Here, we simulated 10,635 coil placements around the motor hand area at 0.7 mm resolution in each of 100 head models (1.06 million FEM simulations) and determined how many simulations of a new subject the per-subject linear model needs (Fig. 1). We found that it localizes the hotspot to within a voxel from 20 simulations, closely reproduces FEM reference from 50 simulations, and extrapolates from a small part of the placement region to the rest, without any training. At a second target, it was as accurate with up to 30 simulations, and the error it reaches with a given number of simulations could be predicted from the primary fields before any simulation. We then trained a neural network on 70 other subjects that, like the physics, is linear in the primary field. Without any simulation of a new subject, it predicts the field with about a millimeter of hotspot error, and combined with the subject’s simulations, it roughly halves the number of simulations needed. Weighing these gains against the cost of training, we found that the linear model suffices for few subjects and new targets, whereas a pretrained network pays off when a target and coil are used for many subjects.

**Figure 1:**
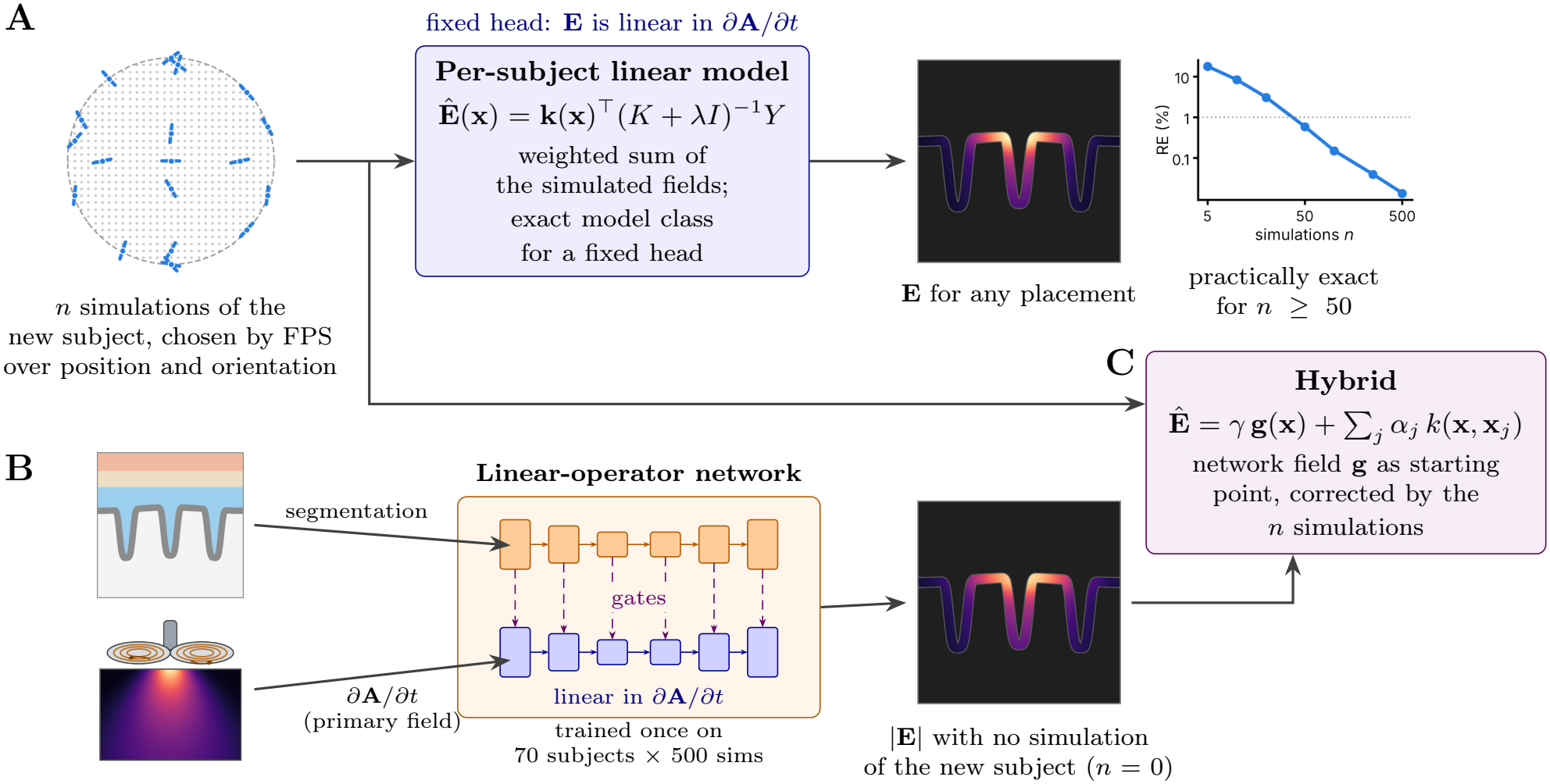
Overview. **(A)** For a fixed head, the E-field is a linear function of the primary field *∂***A***/∂t* of the coil (Eqs. 1–2). The per-subject linear model is fitted to *n* FEM simulations of the new subject, chosen by farthest point sampling (FPS) over coil position and orientation, and predicts the field of any other placement as a weighted combination of the simulated fields (Eq. 3). **(B)** A neural network pretrained on 70 other subjects predicts the field from the tissue segmentation and *∂***A***/∂t* without any simulation of the new subject (zero-shot, i.e., for a head it has not seen). Like the physics, the network is linear in *∂***A***/∂t* for a given head: an anatomy U-Net computes gates that modulate, at every scale, a linear U-Net applied to *∂***A***/∂t* (Section 2.5). **(C)** In the hybrid, the network prediction is the starting point (prior), which the linear model corrects with the *n* simulations (Eqs. 8–S1). All methods are evaluated on the same held-out placements of each test subject as a function of *n*. Cortex, primary-field and E-field images are schematic.

## 2 Methods

### 2.1 Head Models, Simulations and Region of Interest

#### Ethics

This study used only publicly available, de-identified data from the Human Connectome Project [38], which were acquired with informed consent under protocols approved by the Washington University institutional review board and used under the HCP Open Access Data Use Terms. No new data were collected.

We used 100 publicly available subject-specific head models [39], generated with the `headreco` pipeline of SimNIBS [2, 40] from T1- and T2-weighted MRI scans of healthy young adults [38]. Image acquisition and preprocessing followed the HCP minimal preprocessing pipelines [41]. Each head model distinguishes five tissue classes: gray matter (GM), white matter (WM), cerebrospinal fluid (CSF), skull, and scalp. We used the standard isotropic SimNIBS conductivities (WM 0.126, GM 0.275, CSF 1.654, skull 0.010, scalp 0.465 S/m).

E-fields were computed with SimNIBS 4.5.0 for the MagVenture Cool-B65 figure-of-eight coil (SimNIBS dipole coil model, .ccd) at a current rate of change of *dI/dt* = 1.49 A/µs. Under the quasi-static approximation, the electric potential *ϕ* is obtained from

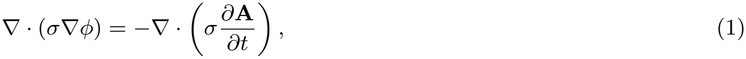

where *σ* is the tissue conductivity and **A** the magnetic vector potential of the coil in free space (Coulomb gauge; computed from the magnetic dipoles of the coil model). The total E-field is

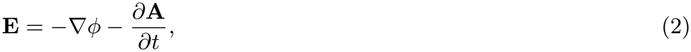

with −*∂***A***/∂t* the primary field induced by the coil and −∇*ϕ* the secondary field of the charges that accumulate at conductivity boundaries. The primary field depends only on the coil and its placement and is computed in milliseconds; the secondary field depends on the anatomy and requires the simulation. Equation (1) was solved with first-order tetrahedral finite elements using the default solver settings of SimNIBS 4.5 [21]; each coil placement was simulated separately. For a fixed head model and conductivities, the map from *∂***A***/∂t* to **E** is linear (Eqs. 1–2); the anatomy enters only through *σ*. In other words, every head has a fixed rule, a linear operator, that turns any primary field into the total field, and fields of different placements superimpose. This linearity is the basis of the per-subject linear model (Section 2.3) and of the network (Section 2.5).

For each subject, coil placements were defined on a planar circular grid centered on the scalp element closest to the ROI center (Section 2.1) and projected onto the scalp surface; the coil was placed tangentially, 2 mm above the scalp. The grid had a radius of 30 mm, a spacing of 2 mm, and 15 coil orientations in steps of 24°, giving 10,635 placements per subject and 1,063,500 simulations in total. For every placement, *∂***A***/∂t* and **E** were mapped from the mesh onto the subject’s 0.7 mm isotropic voxel grid (the grid of the HCP T1-weighted image), and a 128^3^-voxel cube around the ROI center was stored, of which the central 64^3^ voxels were used. The E-field magnitude |**E**| was stored for all subjects; the vector components (*E*_*x*_, *E*_*y*_, *E*_*z*_) were stored for ten subjects (subjects 1–10) because of storage limits.

All fields are reported in V/m at *dI/dt* = 1.49 A/µs, without normalization. Because **E** scales linearly with *dI/dt*, absolute values and errors scale by the same factor at experimental intensities (typically 50–150 A/µs), whereas relative errors, hotspot overlap and distances are unaffected.

#### Region of interest

The ROI approximates the cortical representation of the left first dorsal interosseous (FDI) muscle. Its center is the GM voxel closest to the subject-space transform of the MNI152 coordinate (−37, −21, 58) from a meta-analysis of primary motor cortex [42]. Around this voxel, a cube of 64^3^ voxels of 0.7 mm (44.8 × 44.8 × 44.8 mm) was extracted. On average, the ROI contained 68,800 ± 5,600 GM voxels (mean ± SD over subjects), about 26% of the cube.

The ROI is restricted to the target region by design: mapping and closed-loop optimization need millimeter accuracy in one cortical region but no prediction elsewhere, and the restriction allows 0.7 mm voxels and more than 10,000 simulated placements per subject, which would not be affordable for whole-brain outputs; earlier surrogates likewise focused on the motor cortex [28] or the region near the target [34]. We used the hand area of the primary motor cortex, the most common target of TMS mapping. All models are fitted and evaluated on the GM voxels of the ROI; other tissues enter the network only through its segmentation input.

### 2.2 Test Subjects, Test Placements and Simulation Budget

Subjects were split once into a test set (subjects 1–15), a validation set (16–30) and a training set (31–100). The test set contains the ten subjects with stored vector fields. Test subjects were used neither for training nor for model selection, early stopping, or hyperparameter search of the network.

For every test subject, 20% of the 10,635 placements (2,127) were drawn uniformly at random once and held out as test placements; all methods and all budgets were evaluated on exactly these placements. A new subject was then given a budget of *n* ∈ {5, 10, 20, 50, 100, 250, 500} simulations from the remaining placements, the total number of simulations a user would run. The *n* placements were chosen by farthest point sampling (FPS) [43], which adds each new placement as far as possible from all previous ones and thus spreads the simulations evenly over coil positions and orientations. Distances combined coil position and orientation (Supplementary Section S1). FPS was started at the placement closest to the grid center, so smaller sets are subsets of larger ones. The distance from each test placement to the nearest simulated placement is reported in Supplementary Table S4.

### 2.3 Per-Subject Linear Model

Because **E** is a linear function of *∂***A***/∂t* for a fixed head (Section 2.1), we fitted, per subject, a linear map from the full *∂***A***/∂t* volume of the ROI to **E** in GM on the subject’s *n* simulations (Fig. 1A). This is the exact model class for a fixed head: with enough simulations, it recovers the field of any placement without explicit knowledge of the anatomy, the conductivities or the solver. In words, the field of a new placement is predicted as a weighted sum of the *n* simulated fields, with the weights chosen such that the same weighted sum of the simulated primary fields matches the primary field of the new placement as closely as possible. Formally, this is ridge regression; because there are only *n* simulations but 3 · 64^3^ input values, it was solved in its dual form, which only requires the *n* × *n* matrix of similarities between the simulated primary fields,

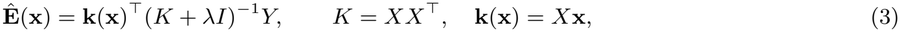

where **x** is the *∂***A***/∂t* field of a placement and the rows of *X* and *Y* are the *∂***A***/∂t* and **E** fields of the *n* simulations. The small penalty *λ* keeps the weights stable when simulated primary fields are similar. It was chosen from 57 log-spaced values (10^−12^ to 10^2^ times tr(*K*)*/n*) by the leave-one-out error, i.e., the error obtained when each simulation is predicted from the remaining *n* − 1, which can be computed without refitting (Supplementary Section S1). The linear model predicts the vector field: reversing the coil current reverses **E** but leaves |**E**| unchanged, so the magnitude alone cannot be a linear function of the primary field. It was therefore evaluated on the ten test subjects with vector data. In practice this is no restriction, because FEM always yields the vector field.

#### Extrapolation

To test whether the linear model requires simulations throughout the placement region, the *n* simulations were additionally drawn only from a restricted part of the grid, and the model was evaluated on the test placements outside it. In space, placements within *R* = 10 or 15 mm of the grid center were simulated and placements farther away were tested; in orientation, the orientations within ± *W* of the reference orientation (*W* = 48°, five orientations, or *W* = 84°, seven orientations) were simulated and the others were tested.

#### Stopping rule

In practice, the test error is unknown when simulating a new subject. The fit provides the leave-one-out prediction *Ŷ*_−*j*_ of each simulated field *Y*_*j*_, i.e., its prediction from the other *n* − 1 simulations, without refitting (Supplementary Section S1), from which we computed the leave-one-out relative error

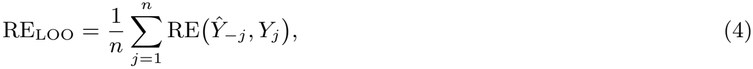

with RE as in Eq. 10, and compared it with the test error. A user would add simulations until RE_LOO_ falls below a chosen threshold.

#### Size of the search region

To test how the required number of simulations depends on the region in which the coil is placed, the simulations and the test placements were both restricted to placements within *R* = 10, 15 or 20 mm of the grid center (962, 2,089 and 3,783 of the 8,508 available placements per subject), and compared with the full grid (*R* = 30 mm).

### 2.4 Second Target Region and Predicted Number of Simulations

For five further test subjects (11–15), we simulated coil placements around the left dorsolateral prefrontal cortex (DLPFC; MNI (− 38, 44, 26)) with the same coil, placement grid, coil distance, conductivities and cube as for M1 (Section 2.1). Per subject, 200 test placements were drawn at random from the grid, and the first 300 FPS placements of the remaining ones were simulated; a budget of *n* simulations consisted of the first *n* of them. The design was fixed before the first simulation.

Before any E-field of these subjects was evaluated, we predicted from the primary fields alone how accurate the linear model would be with *n* simulations. For the simulated placements *S* and a test placement *p*, the relative part of its primary field that the simulated ones do not cover is

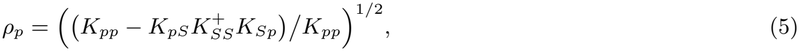

with *K* the Gram matrix of the primary fields (Eq. 3); without regularization, the error of the linear model is the E-field of exactly this part. On the ten M1 subjects with vector fields, the mean RE over test placements followed 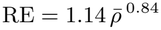 (both in %; least-squares fit of log RE on log 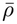 over 100 pairs of 10 subjects and FPS budgets of 10–450 simulations; residual SD 0.18 in natural-log units, i.e., a factor of 1.2), where 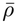 is the mean of *ρ*_*p*_ over the test placements. For each DLPFC subject, 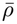 of its test placements gave the predicted RE for every *n* ≤ 300, and the predicted number of simulations for a target RE was the smallest *n* whose prediction plus one SD reached the target. In a leave-one-subject-out test at M1, this number met the target in all ten subjects for RE of 3, 1 and 0.3%.

### 2.5 Neural Network

The network predicts the field of a placement in a new subject without any simulation of that subject (Fig. 1B). Its inputs are the one-hot tissue segmentation **s** (five channels) and the three components of **a** = *∂***A***/∂t*. Like earlier surrogates [29, 36], it receives the coil only through its primary field. Representing anatomy by tissue labels instead of MRI intensities moves the dependence on scanner and sequence from the network to the segmentation step; we did not test data from other scanners.

Because the E-field of a fixed head is a linear function of **a** (Section 2.1), we built this structure into the network: from the anatomy, it predicts the head-specific linear operator and applies it to **a** (linear-operator network, Fig. 1B, Supplementary Fig. S1). One part of the network, a three-dimensional U-Net [44, 45] on **s**, looks only at the anatomy and determines, for every location and spatial scale, how strongly the primary field is amplified or attenuated there. The other part has the same layout but is strictly linear: it passes **a** through convolutions without bias, normalization or activation, each followed by a voxel-wise gain computed from the anatomy (Supplementary Section S2). With **h**_*K*_ the output features of this linear part, the prediction is

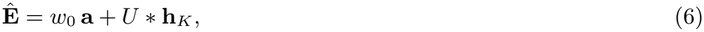

with a scalar *w*_0_ and a 1 × 1 × 1 convolution *U* to three channels. For a fixed head, 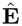 is therefore exactly linear in **a**: it scales with the coil current and changes sign with it. As for the secondary field, the field at a voxel depends on **a** in the whole ROI, and only the dependence of the operator on the anatomy is learned. Training data contain only magnitudes for the training subjects (Section 2.1), so the network was trained on 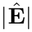 ; the direction of 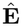 is not constrained by the training loss and is evaluated separately.

Networks were trained with the squared relative error over GM voxels,

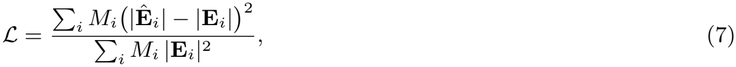

averaged over the placements of a mini-batch, where *M*_*i*_ ∈ {0, 1} is the GM mask of voxel *i. L* is the square of the relative error (Eq. 10), so training weights all placements equally, independent of their field strength. For fine-tuning on vector fields, the magnitudes in Eq. 7 were replaced by the vector differences and norms.

#### Hyperparameter search

Learning rate, number of base feature maps *F*, number of levels *L* and dropout rate were optimized in 24 trials of an evolutionary search that stops unpromising configurations early, training on 500 placements of each of the first 30 training subjects and validating on the 15 validation subjects (Supplementary Section S3, Table S1).

#### Training data and model choice

Because the fields of a subject’s placements span only about 30 dimensions at 0.1% error (Section 3.1), the 10,635 placements of a subject contain far fewer independent examples of its operator than placements, and training on all of them did not lower the validation error (Supplementary Section S4). We therefore trained on 500 FPS-selected placements per subject (35,000 samples from the 70 training subjects; 7,500 from the validation subjects for early stopping). In pilot runs with the loss of Eq. 7, a conventional dual-stream U-Net and the linear-operator network reached the same validation error (6.8 and 6.9%). We chose the linear-operator network because it is exactly linear in **a**, like the field and the linear model, returns the field vector that the hybrid uses as prior (Section 2.6), and converged faster. The choice was made before any evaluation on test subjects.

#### Training

We used AdamW [46] (weight decay 0.01) with an effective batch size of 64, mixed precision [47], a learning rate halved when the validation loss stagnated, and early stopping, for at most 50 epochs (details in Supplementary Section S4). The network was trained with five random seeds. The hybrid and fine-tuning used one reference model, fixed before any evaluation on test subjects as the first of the five to finish training (seed 3); zero-shot results are reported for all five.

### 2.6 Network with Simulations: Hybrid and Fine-Tuning

#### Hybrid

With few simulations, the linear model is underdetermined: the simulated primary fields do not yet cover all others. The hybrid therefore starts from the network prediction and uses the simulations to correct it (Fig. 1C). The prediction for a placement with primary field **x** is the network field **g**(**x**) (Eq. 6), scaled by a weight *γ*, plus a weighted sum of terms that, as in the linear model, express the similarity of its primary field to those of the simulated placements,

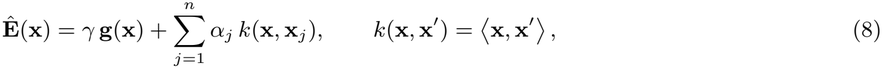

i.e. the linear model of Eq. 3 applied to what the scaled network field leaves unexplained. The weight *γ* is the one for which the scaled network field agrees best with the simulations, and *λ* was selected by the leave-one-out error as for the linear model (closed-form solution in Supplementary Section S1). For *n* = 0, the hybrid is the network itself (*γ* = 1). As *n* grows, the simulations increasingly determine the prediction, *γ* is free to shrink, and the hybrid approaches the linear model. Because the network predicts a vector field, the hybrid also inherits its field direction. The reference base model (Section 2.5) was used; the hybrid has no trainable network weights. It was evaluated on the ten test subjects with vector data, with the same budgets and extrapolation tests as the linear model.

#### Fine-tuning

As a network-only alternative to the hybrid, all weights of the reference model were trained further on the subject’s *n* ≤ 100 simulations (AdamW at half the base learning rate; details in Supplementary Section S5) and evaluated on the same test placements of all 15 test subjects (magnitude).

### 2.7 Evaluation

All methods were evaluated on identical data and test placements (Section 2.2). Published surrogates were not reimplemented, because they differ in head models, coils, output domain, resolution and error metrics and their code is mostly not available; their reported errors are discussed as context only.

#### Primary field

As the simplest estimate, which needs neither a simulation nor a trained network, and as a measure of how much of the field the coil alone explains, we used the scaled primary field,

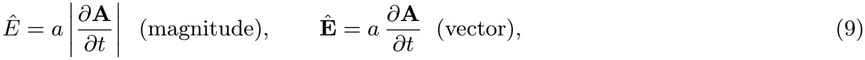

with the scalar *a* fitted by least squares over GM voxels of the *n* simulations; for *n* = 0, a single *a* was fitted on 50 placements of each of five training subjects.

#### Field metrics

All metrics were computed per test placement over the set Ω of the *N* GM voxels of the ROI and then averaged over placements. Let 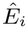 and *E*_*i*_ be the predicted and reference magnitudes at voxel *i* with position **r**_*i*_ (in mm; voxel size 0.7 mm). The relative *L*_2_ error (RE) is

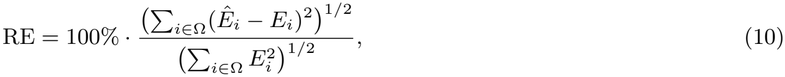

and the mean absolute error (MAE, in V/m) is the mean of 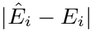 over Ω. An RE of 10% means that the error field has a tenth of the size of the field itself. Both measures are dominated by the high-field region by construction. This is deliberate: mapping and targeting depend on the location and extent of the strong field, whereas errors in weak-field regions are of little consequence for these applications.

Hotspot accuracy was quantified by how well the predicted and reference hotspots overlap and how far apart their centers and maxima are. The hotspot *H* of a field is the set of the 5% of GM voxels with the strongest field, and 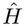 that of the prediction. The hotspot overlap is 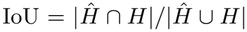, the peak distance *d*_peak_ is the distance between the voxels with the largest predicted and reference field, and the center-of-gravity distance is

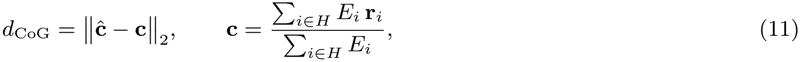

with **ĉ** computed in the same way from the prediction.

For vector predictions, all magnitude metrics were computed from 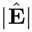 and |**E**|. The angular error at voxel *i* is

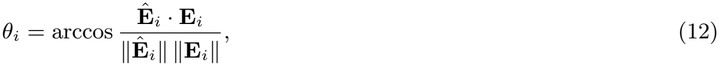

evaluated in the voxels Ω_*θ*_ = {*i* ∈ Ω : |**E**_*i*_| ≥ 0.05 max_*j*_ |**E**_*j*_|}, where the direction of the reference field is well defined. Per placement, we report its median (*θ*_med_) and 95th percentile (*θ*_95_) over Ω_*θ*_, and its median in bins of relative field strength |**E**_*i*_|*/* max_*j*_ |**E**_*j*_ | (0.05–0.25, 0.25–0.5, 0.5–0.75, 0.75–1; Supplementary Table S3).

#### Targeting

To relate the field errors to an application, we used each method to choose the coil placement that maximizes the field at a cortical target, the basic step of E-field-based coil placement. Targets were defined on the reference fields, independent of any method: for test placements selected by FPS, the GM voxel with the largest |**E**| was taken as a target center, keeping centers at least 5 mm apart (20 targets per subject, 13 for one subject). A target *T* consists of the GM voxels within 2 mm of its center (on average 47 voxels). For a placement *p*, let *E*_*T*_ (*p*) be the mean reference |**E**| in *T* and 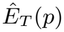 the predicted one. Each method chose 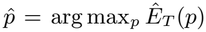 among the 2,127 test placements; the field lost at the target is

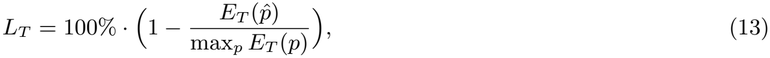

averaged over the targets of a subject. *L*_*T*_ = 0 when the method chooses the best placement. For the primary field, 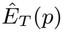 is the mean |*∂***A***/∂t*| in *T*, for which the choice does not depend on a scale factor.

#### Statistics

For each subject, metrics were averaged over its test placements. Results of the linear model, the hybrid, fine-tuning and the primary field are given as mean ± standard deviation across test subjects. Zero-shot results of the network are given as the mean over test subjects, with ± denoting the standard deviation across the five seeds. The hybrid and fine-tuning use only the reference model, and fine-tuning one training run per subject and budget, so their ± reflects differences between subjects only. The seeds vary much less than the subjects: their mean zero-shot errors differ by less than 0.4 percentage points, whereas the subjects range from 4.7 to 8.0% (Table 3). Training-subject performance (Table 3) was computed in the same way on a random 20% of the placements of each training subject. Methods were compared per subject with two-sided Wilcoxon signed-rank tests on the subject means (ten subjects with vector data, 15 otherwise) at each *n*. With ten subjects, the smallest attainable *p* is 0.002; *p* values are reported without correction for multiple comparisons and interpreted descriptively, together with the number of subjects in which one method was better.

## 3 Results

### 3.1 How Many Simulations Does the Linear Model Need?

As a reference, the scaled primary field captures the coarse shape of the total field but not its detail (Table 1). With the scale fitted on training subjects (*n* = 0), it reaches a relative error of 25% on the 15 test subjects, misplaces the hotspot by 4.2 mm (*d*_CoG_; *d*_peak_ = 9.4 mm) and overlaps with the true hotspot by only half (IoU 0.51). Fitting the scale to the subject’s own simulations does not help. Its direction deviates from that of the total field by a median of 17.5°, more in weak-field regions (23°) than in the hotspot (9°; Supplementary Table S3). The primary field alone is therefore too coarse for millimeter-precise mapping.

**Table 1:** Accuracy of the per-subject linear model (Eq. 3) as a function of the number *n* of simulations of the subject, on the held-out test placements (2,127 per subject). The scaled primary field (Eq. 9) is shown as a reference; its fitted scale barely depends on *n* (RE 25.4–25.7% for *n* = 5–50), so one row is shown. Mean ± SD across the ten test subjects with vector data. Metrics as defined in Eqs. 10–12; MAE in V/m at *dI/dt* = 1.49 A/µs.

| **Method** | ***n*** | **RE (%)** | **MAE (V/m)** | ***d*<sub>CoG</sub> (mm)** | ***d*<sub>peak</sub> (mm)** | **IoU** | ***θ*<sub>med</sub> (°)** | ***θ*<sub>95</sub> (°)** |
|---|---|---|---|---|---|---|---|---|
| Primary field | 5–50 | 25.6 ± 1.9 | 0.148 ± 0.011 | 4.28 ± 0.72 | 8.89 ± 1.09 | 0.512 ± 0.019 | 17.5 ± 1.9 | 50.8 ± 4.6 |
| Linear model | 5 | 17.8 ± 2.1 | 0.099 ± 0.016 | 6.29 ± 0.67 | 9.22 ± 1.72 | 0.578 ± 0.031 | 7.16 ± 1.63 | 26.8 ± 6.3 |
|  | 10 | 8.34 ± 0.51 | 0.048 ± 0.005 | 1.92 ± 0.26 | 3.50 ± 0.86 | 0.819 ± 0.015 | 3.14 ± 0.34 | 13.2 ± 1.4 |
|  | 20 | 3.10 ± 0.42 | 0.018 ± 0.002 | 0.66 ± 0.06 | 1.19 ± 0.20 | 0.934 ± 0.005 | 1.28 ± 0.16 | 4.67 ± 0.37 |
|  | 50 | 0.59 ± 0.08 | 0.0034 ± 0.0005 | 0.12 ± 0.02 | 0.17 ± 0.03 | 0.988 ± 0.002 | 0.25 ± 0.04 | 0.99 ± 0.12 |
|  | 100 | 0.15 ± 0.02 | 0.0009 ± 0.0002 | 0.029 ± 0.007 | 0.049 ± 0.025 | 0.997 ± 0.001 | 0.068 ± 0.008 | 0.27 ± 0.03 |
|  | 250 | 0.040 ± 0.010 | 0.0003 ± 0.0001 | 0.007 ± 0.003 | 0.013 ± 0.014 | 0.999 ± 0.000 | 0.018 ± 0.005 | 0.074 ± 0.015 |
|  | 500 | 0.014 ± 0.005 | 0.0001 ± 0.0000 | 0.003 ± 0.001 | 0.003 ± 0.006 | 1.000 ± 0.000 | 0.003 ± 0.002 | 0.035 ± 0.006 |

The per-subject linear model improves rapidly with the number of simulations (Table 1, Fig. 2). Five simulations reduce the relative error compared with the primary field (18% vs. 26%) but not yet the hotspot error (6.3 vs. 4.3 mm). With ten simulations, the error drops to 8.3% and 1.9 mm, and with 20 to 3.1% and 0.66 mm, below the voxel size of 0.7 mm. With 50 simulations, the linear model closely reproduces the FEM reference: the relative error is 0.6%, the hotspot is located to within 0.12 mm, and the median angular error is 0.25°. The errors keep falling with more simulations, to 0.15% at *n* = 100 and 0.014% at *n* = 500. This accuracy does not result from test placements that lie close to simulated ones: at *n* = 50, the nearest simulated placement with a similar orientation is a median of 8.7 mm away, and fewer than 5% of the test placements have a simulated placement within 2 mm and 24° (Supplementary Table S4). For *n* ≥ 50, the regularization selected by leave-one-out is negligible, i.e., the model interpolates the simulated fields. Figure 3 illustrates this for a typical placement: the primary field and the linear model with five simulations misplace the hotspot and err in magnitude by more than 10% of the maximum, whereas with 20 simulations the errors are small and with 50 they vanish in both magnitude and direction. The network without simulations already places the hotspot correctly but errs in direction, which five simulations correct in the hybrid.

**Figure 2:**
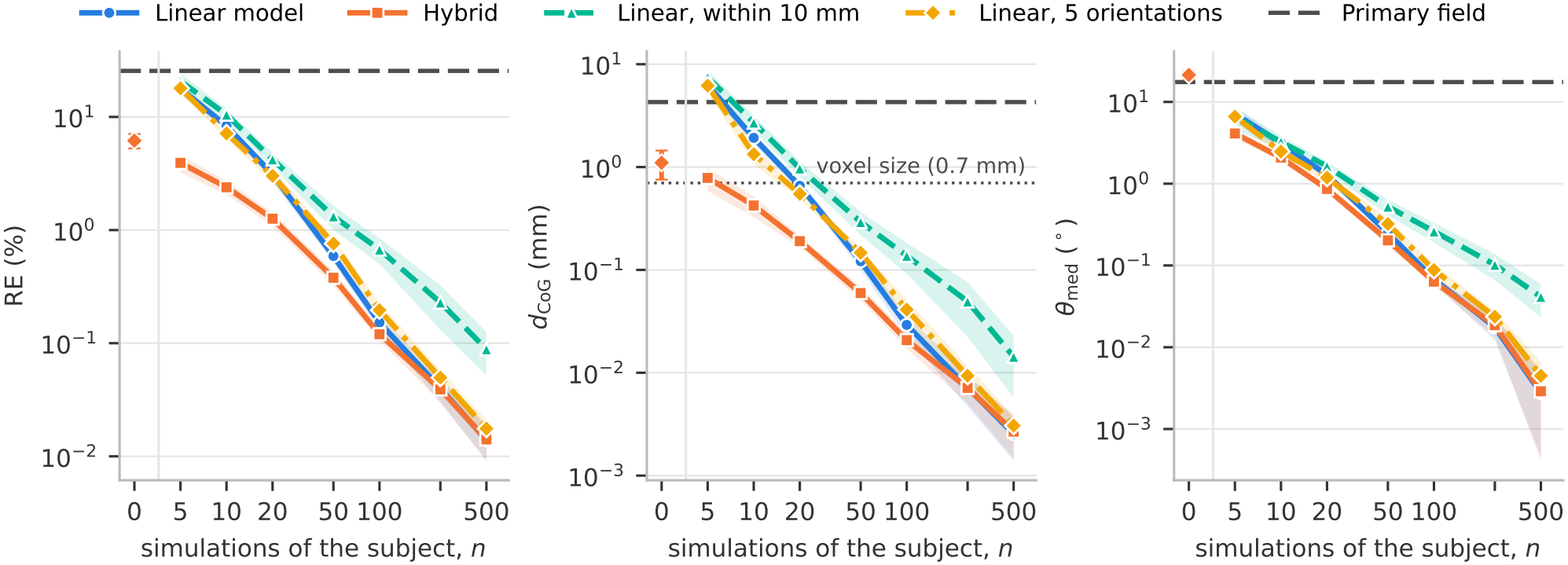
Error as a function of the number of simulations of the subject. Relative error (left), hotspot center-of-gravity distance (middle) and median angular error (right) of the per-subject linear model (blue) and the hybrid (orange) on the held-out test placements, mean ± SD (band) across ten test subjects. Linear model extrapolating in space (green, dashed): simulations only within 10 mm of the grid center, tested beyond 10 mm; extrapolating in orientation (yellow, dash-dotted): simulations only at five orientations (0 ± 48°), tested at the other ten. Dark dashed line: scaled primary field (*n* = 0). The hybrid at *n* = 0 (diamond) is the zero-shot network. Both axes logarithmic.

**Figure 3:**
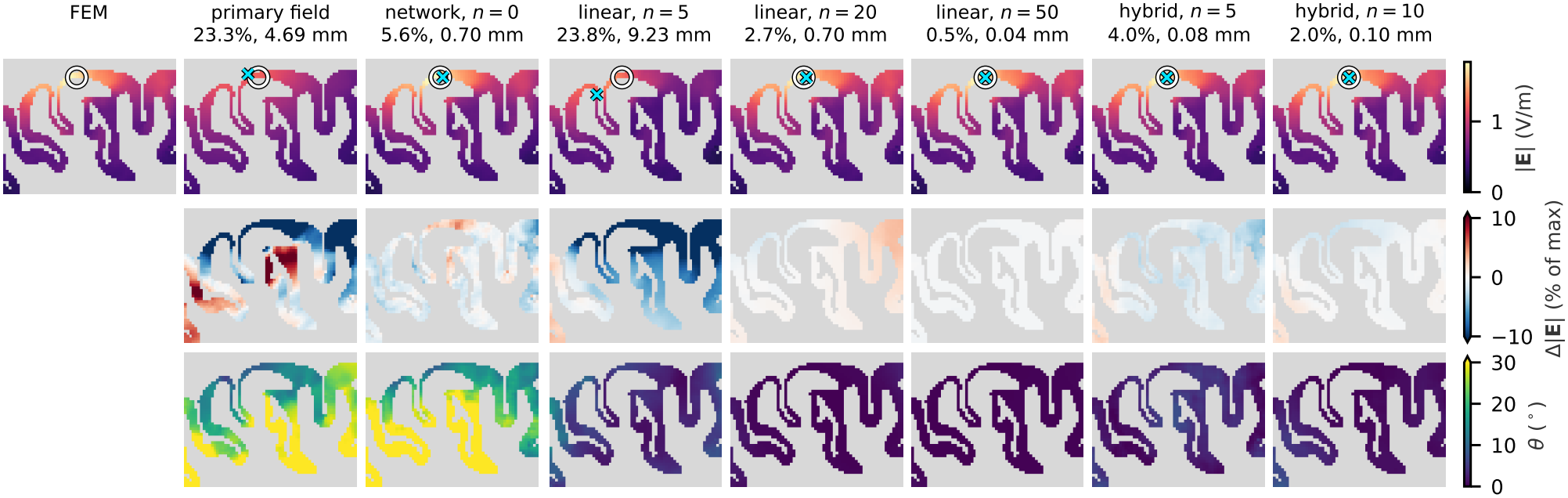
Example predictions. One test placement of one test subject, chosen by a fixed rule: the subject whose mean relative error of the linear model at *n* = 20 is the median of the ten subjects, and its test placement with the median error. Gray matter in one slice through the reference hotspot. Rows: field magnitude (white circle: center of gravity of the reference hotspot, the top 5% of GM voxels; cyan cross: that of the prediction; both projected onto the slice), magnitude error in percent of the reference maximum, and angular error *θ* (Eq. 12; shown where |**E**| *≥* 5% of the maximum). Titles: relative error and *d*_CoG_ of this placement. Columns: primary field, network without simulations (*n* = 0), linear model with *n* = 5, 20 and 50 simulations, and hybrid with *n* = 5 and 10.

That a few dozen simulations suffice reflects the low dimension of the fields (Supplementary Fig. S3). The E-fields of all 10,635 placements of a subject can be represented by 13–14 basis fields with a relative error of 1% and by 28–31 with 0.1% (vector fields in GM, all ten subjects). No prediction built from *n* simulated fields can represent all fields more accurately than the best *n* basis fields, so at least 13 simulations are needed for 1%. The simulated placements come close to this bound: the best combination of the 20 simulated fields would represent the test fields with an error of 0.8%, that of 50 with 0.05%. The linear model stays above this because it infers the combination from the primary field, and the primary fields have more dimensions (22–24 basis fields for 1%, 61–95 for 0.1%). The number of simulations the linear model needs is therefore set by the primary fields, which require no FEM simulation (Supplementary Section S9): across the budgets of the ten subjects, its relative error was 0.6–2.1 times the part of the test primary fields that the simulated ones do not cover (Section 2.4). The dimension grows only slowly with the size of the placement region, from 9–10 basis fields for 1% within 10 mm of the grid center to 13–14 within 30 mm.

Because the linear model is exact for a fixed head (Section 2.1), its error reflects only how well the primary fields of the simulated placements span those of all other placements. The steep decline between 10 and 100 simulations therefore shows that, within the placement grid of 30 mm radius, the primary fields of all 10,635 placements lie close to a subspace of a few dozen dimensions: the primary field of any placement can be composed, to good approximation, of a few dozen basic field patterns, and so can its total field. Consistent with this, placements drawn at random instead of by FPS give the same error up to *n* = 50 (3.0 vs. 3.1% at *n* = 20).

#### Extrapolation beyond the simulated placements

The linear model does not need simulations throughout the placement region (Table 2, Fig. 2). Fitted only to placements within 10 mm of the grid center, it predicts placements 10–30 mm away with a relative error of 1.3% and *d*_CoG_ = 0.29 mm at *n* = 50; fitted only to five of the fifteen orientations, it predicts the other ten with 0.76% and 0.15 mm. The error grows gradually with the distance from the simulated region, at *n* = 50 from 0.30% at 10–14 mm to 2.1% at 26–31 mm, and is largest for orientations rotated by about 90° relative to the simulated ones. The low-dimensional structure is thus a property of the coil field in the ROI rather than of a densely sampled grid, and simulations of a compact region around the expected target also predict placements further away.

**Table 2:** Extrapolation of the linear model. Simulations were drawn only from placements within radius *R* of the grid center (space) or within *±W* of the reference orientation (orientation); test placements are those of the fixed test set outside this region. Relative error (%) and *d*_CoG_ (mm), mean ± SD across ten subjects.

| **Simulated** | **Tested** | ***n* = 10** | ***n* = 20** | ***n* = 50** | ***n* = 100** |
|---|---|---|---|---|---|
| all | all | 8.34, 1.92 | 3.10, 0.66 | 0.59, 0.12 | 0.15, 0.03 |
| *R* ≤ 15 mm | 15–30 mm | 9.06, 2.31 | 3.69, 0.83 | 0.98, 0.20 | 0.41, 0.09 |
| *R* ≤ 10 mm | 10–30 mm | 10.5, 2.71 | 4.22, 0.97 | 1.32, 0.29 | 0.67, 0.14 |
| *W* = 48° (5 orient.) | other 10 | 7.14, 1.33 | 3.02, 0.55 | 0.76, 0.15 | 0.20, 0.04 |
| *W* = 84° (7 orient.) | other 8 | 7.91, 1.70 | 2.75, 0.59 | 0.55, 0.11 | 0.15, 0.03 |

**Table 3:** Zero-shot performance of the network (no simulations of the subject) on 15 test subjects and, for comparison, on 15 of its training subjects at the fixed test placements. Mean over subjects; test subjects: ± SD across five seeds; training subjects: reference model.

| **Metric** | **Training subjects** | **Test subjects** | **Primary field** |
|---|---|---|---|
| RE (%) | 2.91 | 6.24 ± 0.17 | 25.2 |
| MAE (V/m) | 0.017 | 0.037 ± 0.001 | 0.155 |
| *d*<sub>CoG</sub> (mm) | 0.29 | 1.13 ± 0.04 | 4.21 |
| *d*<sub>peak</sub> (mm) | 2.58 | 3.76 ± 0.06 | 9.44 |
| Hotspot IoU | 0.928 | 0.850 ± 0.003 | 0.511 |

### 3.2 Using the Linear Model in Practice

#### When to stop simulating

For a new subject, the test error is unknown, but the leave-one-out error on its simulations (Eq. 4) is available without additional cost. It overestimates the test error by a factor of 1.1–1.8 (Fig. 4A), from 1.8 at *n* = 5 to 1.1 at *n* = 500. The test error exceeds the leave-one-out error in only 3 of 70 subject–budget pairs, and then by at most 3%. It is therefore a reliable, conservative stopping rule: simulating until it falls below 5% stops at *n* = 20 in nine of ten subjects (test errors 2.5–4.1%) and at *n* = 50 in one (0.67%); a threshold of 1% stops at *n* = 50 in eight subjects (test errors 0.45–0.71%) and at *n* = 100 in two (0.18% each).

**Figure 4:**
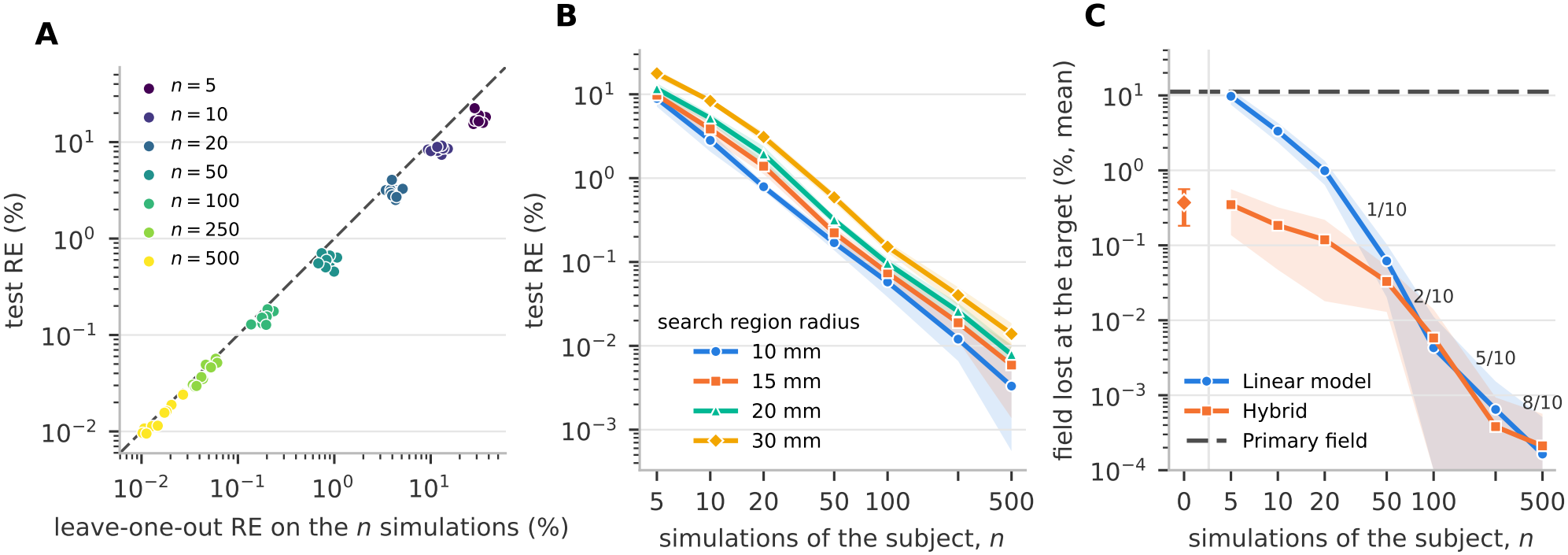
The linear model in practice. **(A)** Leave-one-out relative error on the *n* simulations (Eq. 4) against the relative error on the test placements; one point per subject and budget, dashed line: identity. Points below the line mean that the leave-one-out error overestimates the test error. **(B)** Test relative error for coil placements restricted to regions of radius *R* around the grid center, with simulations from the same region. **(C)** Field lost at a cortical target when the coil placement is chosen from the predicted fields (Eq. 13), mean over targets per subject, for the linear model (blue) and the hybrid (orange; diamond at *n* = 0: zero-shot network); dashed line: placement chosen from the primary field. Numbers: subjects for which, with the linear model, the best placement was chosen for every target (loss exactly 0); they are included in the mean, and the band is cut off at the bottom of the axis. Mean ± SD (bands) across ten subjects; logarithmic axes.

#### Size of the search region

The number of simulations needed grows with the region in which the coil may be placed, but much more slowly than its area (Fig. 4B). For a relative error below 1%, 17 simulations suffice for placements within 10 mm of the center, 23 within 15 mm, 28 within 20 mm and 37 for the full grid of 30 mm radius; nine times the area thus requires only 2.2 times the simulations. When the target region is known in advance, a smaller search region saves further simulations: with 20 simulations, the relative error is 0.79% within 10 mm, compared with 3.1% for the full grid.

#### Targeting

The field errors translate directly into the choice of the coil placement (Fig. 4C). Choosing the placement for a cortical target from the primary field loses on average 11% of the field that the best placement achieves at the target, and 28% or more for one target in ten; the chosen placement lies a median of 3.9 mm and 64° away from the best one. The linear model with five simulations is no better (9.7%). With more simulations, the loss falls steeply, to 3.3% at *n* = 10, 1.0% at *n* = 20 and 0.06% at *n* = 50. At *n* = 50, the linear model chooses the best placement for 76% of the targets, and no target loses more than 1.1%. About 20 simulations are therefore sufficient for E-field-based targeting, and with 50 the choice is practically identical to that based on FEM. With the network as prior (Section 3.4), the loss is below 0.4% already without any simulation of the subject.

### 3.3 A Second Target Region

At the DLPFC, in five further subjects (Section 2.4), the linear model was as accurate as at M1 with up to about 30 simulations (Supplementary Fig. S4A, same FPS budgets at both targets): with 20 simulations, the relative error was 3.4% (M1: 3.1%) and the hotspot error 0.77 mm (0.66 mm). With more simulations, the error fell more slowly than at M1, to 1.1% at *n* = 50 (0.63%) and 0.51% at *n* = 100 (0.15%), and it leveled off at 0.1–0.7% beyond about 150 simulations; from *n* = 50 on, the hotspot error was at most 0.41 mm in every subject. The E-fields themselves were as low-dimensional as at M1: the best combination of the simulated fields reproduced the test fields almost equally well at both targets (0.06% vs. 0.05% at *n* = 50; Supplementary Fig. S4B). The difference lay in the primary fields, of which the simulated ones left a larger part uncovered at the DLPFC (1.2% vs. 0.38% at *n* = 50), probably because the cube around this superficial target (16 mm below the scalp) includes scalp close to the coil. This was predicted from the primary fields alone, before any E-field of these subjects was evaluated: across all budgets, the measured error differed from the predicted one by a factor of 1.5 (geometric SD; Supplementary Fig. S4C). The predicted number of simulations for an error of 3% was 24–26 in four subjects and 93 in one, and the measured error at these numbers was 1.0–2.6% in all five. For 1%, the prediction was 47–73 simulations in four subjects, with measured errors of 0.68–1.10%, and more than 300 in the subject whose error leveled off highest (Supplementary Table S5).

### 3.4 The Network Without and With Simulations

#### Without simulations (zero-shot)

The hyperparameter search selects a shallow network with two levels, 32 base feature maps, a learning rate of 4.5 · 10^−4^ and a dropout rate of 0.36 (Supplementary Table S1), which reaches a relative error of 7.2% and *d*_CoG_ = 1.19 mm on the validation subjects when trained on 30 subjects. Trained on all 70 training subjects, the five seeds reach 6.24 ± 0.09% on the validation subjects.

On the 15 test subjects, without any of their simulations, the network predicts the field with a relative error of 6.2% and misplaces the hotspot by 1.1 mm (Table 3). It is four times more accurate than the primary field (25%, 4.2 mm), and more accurate in every test subject (Supplementary Fig. S2). The seeds differ by less than 0.4 percentage points, less than the subjects (4.7–8.0%). In field accuracy, the zero-shot network corresponds to the linear model with about 13 simulations (Fig. 2). For targeting it does better still: choosing the placement from its prediction loses on average 0.37% of the achievable field at the target (at most 3.7%; best placement for 54% of the targets), less than the linear model with 20 simulations (1.0%; Table 4). On 15 of its training subjects, the network reaches 2.9% and 0.29 mm, less than half its error on new subjects: the zero-shot error is dominated by generalization to new heads. Its direction, which the magnitude-based training loss does not constrain, is worse than that of the primary field (median angular error 21° vs. 17.5°), most of all where the field is weak (27°); in the strongest quarter of the field, it deviates by 10°, about as much as the primary field (9°; Supplementary Table S3). Before the first simulation has finished, the network thus provides a hotspot accurate to about one millimeter and near-optimal coil placements, but not the field direction.

**Table 4:**
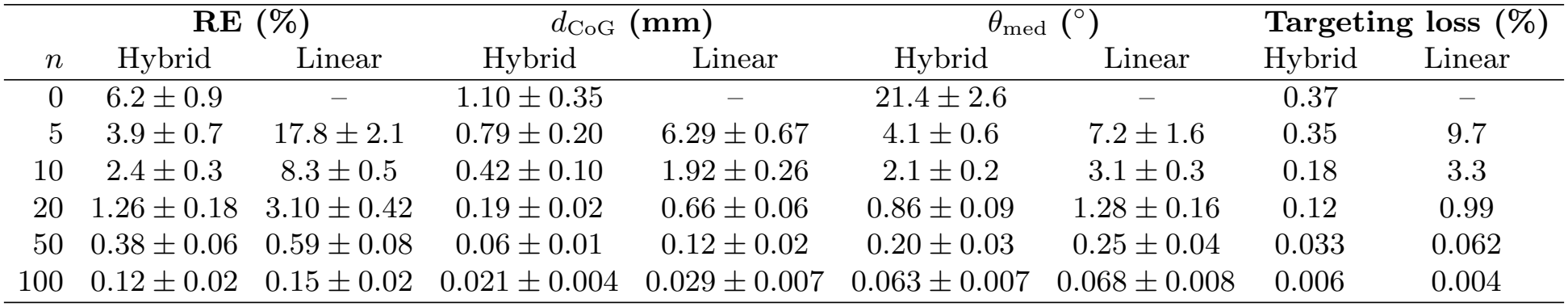
Hybrid (network prior plus simulations) and linear model as a function of the number of simulations *n*; network: reference model; *n* = 0: its zero-shot prediction. Relative error, hotspot center-of-gravity distance, median angular error and field lost at the target when the placement is chosen from the prediction (Eq. 13; mean over targets); mean ± SD across ten test subjects. Primary field: RE 25.4%, *d*_CoG_ = 4.28 mm, *θ*_med_ = 17.5°, targeting loss 11.2%.

#### Network prior for few simulations (hybrid)

Combined with the subject’s own simulations (Eq. 8), the network roughly halves the number of simulations needed (Table 4, Fig. 2). With 5 simulations, the hybrid reaches a relative error of 3.9% and *d*_CoG_ = 0.79 mm, where the linear model reaches 17.8% and 6.3 mm; with 10 simulations, 2.4% and 0.42 mm against 8.3% and 1.9 mm; with 20, 1.3% and 0.19 mm against 3.1% and 0.66 mm. The hybrid was more accurate in all ten subjects at every budget up to *n* = 100 (Wilcoxon *p* = 0.002; Supplementary Fig. S2). The advantage shrinks from a factor of 4.6 at *n* = 5 to 1.6 at *n* = 50 and vanishes from 250 simulations on. Interpolated between the budgets, a relative error below 2% requires about 13 simulations with the hybrid and 28 with the linear model, below 1% about 25 and 40, and a hotspot accurate to 0.5 mm (*d*_CoG_) about 9 and 25. A few simulations also correct the direction that the network did not learn: with 5 simulations, the median angular error falls from 21° to 4.1° (linear model 7.2°), and to 3° in the strongest quarter of the field. For targeting, the hybrid loses 0.35%, 0.18% and 0.12% of the achievable field at 5, 10 and 20 simulations, compared with 9.7%, 3.3% and 1.0% for the linear model. The fitted prior weight stays close to one up to 100 simulations (*γ* = 0.90–1.1). The hybrid keeps its advantage when the simulations are restricted to a part of the placements: with 20 simulations within 10 mm of the grid center, it predicts placements 10–30 mm away with 1.5% and 0.21 mm (linear model 4.2% and 0.97 mm), and with 20 simulations at five orientations, the other ten with 1.2% and 0.18 mm (3.0% and 0.55 mm).

#### Fine-tuning

Training all weights of the network on the subject’s simulations improves on the zero-shot network but levels off at a relative error of about 2% (15 test subjects; Supplementary Table S2): from 6.0% without simulations to 4.3% with 5, 3.0% with 10 and 2.1% with 100. With 5 and 10 simulations, it locates the hotspot center more accurately than the hybrid (*d*_CoG_ 0.62 vs. 0.79 mm and 0.32 vs. 0.42 mm in the ten subjects with vector data, better in 9 of 10), but its relative error, peak distance and hotspot overlap are worse in at least 9 of 10 subjects. From 20 simulations on, the hybrid is better in every measure and every subject, and from 50 on, so is the linear model (relative error 0.59% vs. 2.4%). Fine-tuning predicts magnitudes only.

### 3.5 Computational Cost

Prediction times were measured on one NVIDIA A100 GPU (40 GB), averaged over 50 passes after 10 warm-up passes, with stored matrices and inputs of the real size. The linear model predicts one placement in 0.04 ms (*n* = 5) to 2.8 ms (*n* = 500) in double precision, and in 0.01–0.12 ms per placement in batches of 32. The network (3.3 million parameters) needs 28 ms for a single placement (20 ms in mixed precision) and 6.7 ms per placement in batches of 64, so the hybrid, one network pass plus the kernel term of Eq. 8, predicts a placement in about 20–30 ms. Because the hybrid is linear in the primary field, the network fields for a fixed placement grid can also be computed once in advance (10,635 placements in about 70 s), after which the hybrid predicts at the speed of the linear model. Fitting the linear model takes 0.3 s (*n* = 5) to 166 s (*n* = 500) on one CPU node; the hybrid additionally requires one network pass per simulation. Fine-tuning takes 1–3 min per subject and budget on one A100 GPU. One FEM simulation takes about 2.7 node-minutes on the bwHPC cluster (10,635 simulations per subject in about 15 h on 32 CPU nodes), so the 50 simulations after which the linear model closely reproduces the FEM reference cost 2–3 node-hours per subject and run in parallel. The training data of the network (35,000 simulations of 70 subjects) correspond to about 1,600 node-hours, and each of the five seeds was trained in about 12 h on one A100 GPU (60 GPU hours in total).

## 4 Discussion

The E-field induced by TMS is the physical link between stimulation and its effects on neural activity, and adaptive, closed-loop motor mapping needs E-field estimates that are both accurate and fast enough to guide the next stimulation during the experiment [3, 4, 12, 13, 19]. The present study shows that, once a head model of the subject is available, this requirement is met by two complementary models. A per-subject linear map from the primary field to the E-field, fitted to a few dozen FEM simulations of the subject, needs no training: with 20 simulations it localizes the hotspot to within a voxel, and with 50 it closely reproduces the FEM reference, extrapolates from a small part of the placement region to the rest, and identifies near-optimal coil placements relative to the FEM reference. A neural network trained on 70 other subjects predicts the field before any simulation of the subject exists, with 6.2% relative error and 1.1 mm hotspot error, comparable to the linear model with about 13 simulations, and already chooses near-optimal coil placements. As a prior of the linear model (hybrid), it roughly halves the number of simulations needed, so that 5–10 simulations give a sub-millimeter hotspot. Fine-tuning the network on the same simulations, in contrast, levels off at about 2% relative error and is outperformed by the hybrid from 20 simulations on and by the linear model from 50.

The accuracy of the linear model follows directly from the physics of TMS. For a fixed head with fixed conductivities, the quasi-static E-field is a linear function of the primary field (Eqs. 1–2). The linear model therefore has the same structure as the physics and can represent the field of a fixed head exactly; its error reflects only how well the primary fields of the simulated placements represent those of all other placements. That 50 simulations reduce this error to 0.6% and the hotspot error to 0.12 mm, and that simulations from a small part of the placement region generalize to the rest, reflects the low dimension of the fields: the E-fields of all placements within 30 mm of a target, in all orientations, are composed of 13–14 basic field patterns to within 1% and of about 30 to within 0.1%, and the primary fields of somewhat more. This agrees with the smoothness of coil fields and with fast numerical methods that expand the field of a head in a small number of precomputed modes [25–27]. The linear model needs no access to the solver, only solved placements, so any FEM pipeline can be used unchanged. For mapping experiments with a known target region, this gives a simple recipe: simulate about 50 placements (2–3 node-hours, in parallel), fit the linear model in seconds, and evaluate any further placement in less than 3 ms.

Three further results make the linear model practical. Its leave-one-out error, available at no extra cost, is a conservative stopping rule; the number of simulations grows only 2.2-fold for a ninefold search region; and with 50 simulations, its remaining errors no longer affect the choice of the coil placement (0.06% field loss at the target, compared with 11% for the primary field). The simulated placements need not be chosen carefully: the fields of FPS-selected placements come within a factor of about three of the best possible basis fields (Section 3.1).

These results define the role of a pretrained surrogate: it does not replace the simulations of the subject but makes each of them count more. The linear model is limited not by the simulated E-fields, which already contain nearly all field patterns, but by inferring how to combine them from the primary field, which has more dimensions (Section 3.1). In the hybrid, the network supplies the field for the part of the primary field that a few simulations cannot yet represent, and the simulations correct the network where they can. The gain is therefore largest where the linear model is underdetermined and where it matters most for mapping: with 5–20 simulations, the placement chosen from the hybrid loses 0.1–0.4% of the achievable field at the target, compared with 1–10% for the linear model. Correcting the network linearly with the subject’s simulations takes seconds and keeps improving with every simulation, because the correction is exact in its model class. Fine-tuning all weights by gradient descent takes minutes and levels off at about 2%, limited by what the network can represent and learn from a few fields; only at 5–10 simulations does it locate the hotspot center slightly better than the hybrid. The field direction illustrates this division of labor. Trained on magnitudes only, the network predicts the direction worse than the primary field (21° vs. 17.5° median angular error), but five simulations bring the hybrid to 4.1°, below the 7.2° of the linear model. Training on vector fields, which we stored only for the test subjects, would constrain the direction directly.

Zero-shot prediction matters even when simulations are cheap, because a head model is often available only shortly before a session. The zero-shot network localizes the hotspot to about one millimeter and chooses coil placements that lose on average 0.4% of the achievable field at a target, so targeting is possible as soon as the head model exists. Its relative error of 6.2% lies below the 8–25% reported for published surrogates on unseen subjects [29–31]; because ROI, resolution, coil, head models and metrics differ, these numbers are context rather than a comparison. The network also extends the reach of a few simulations in space: with 20 simulations near the grid center, the hybrid predicts distant placements three times more accurately than the linear model.

One possible explanation for the remaining zero-shot error lies in what the network has to learn. Because the field depends on the coil through only about 30 dimensions (at 0.1% error), each training subject provides essentially one example of the head-specific rule that turns the primary field into the total field, and the network learns from 70 examples rather than from 35,000 or 744,000 samples. Consistent with this, training on all 10,635 placements per subject did not improve the validation error over 500 placements. The limit is generalization to new heads: on its training subjects, the network reaches a relative error of 2.9% and *d*_CoG_ = 0.29 mm, less than half its error on new subjects (6.2%, 1.1 mm). Two properties of new heads may explain this gap: the field in the ROI also depends on tissue outside the 44.8 mm cube, which the network does not see, and on the exact orientation of tissue boundaries, which a 0.7 mm segmentation represents only approximately. More head models, a larger anatomical context at coarser resolution and vector-valued training data are therefore more promising than more placements per subject.

For closed-loop and adaptive mapping, which evaluate the E-field for many candidate placements while the experiment runs [7, 12–14] and aim at millimeter precision [15, 19], both models meet the speed requirement: the linear model predicts a placement in less than 3 ms, the hybrid in 20–30 ms, or as fast as the linear model when the network fields of the placement grid are computed in advance. The relevant cost is therefore not inference but simulation, and the two models differ in when this cost is paid. The linear model needs about 50 simulations for every new subject but no training, and it applies unchanged to any target region, coil and FEM pipeline. The network has to be trained once for a given target region and coil, here on 35,000 simulations (about 1,600 node-hours) and in 12 GPU hours. It then saves about 15 simulations per subject for a relative error below 1% or a hotspot accurate to 0.5 mm, and all of the 20 simulations the linear model needs for accurate targeting. Since 50 simulations cost 2–3 node-hours and run in parallel, the linear model is the natural choice for studies with few subjects and for new targets or coils. The hybrid pays off where a trained network is reused: in large studies or clinical routines with a fixed target and coil, at sites without a computing cluster, where 5 instead of 50 simulations shorten the preparation on a single machine from about two hours to about a quarter of an hour, and whenever the field is needed before simulations can be run. Shared pretrained networks for common targets and coils would provide this benefit without the training cost, and because about 50 simulations capture the operator of a head almost completely, far fewer than 500 placements per training subject may suffice (not tested here). This study has limitations. First, the reference fields are FEM solutions with standard isotropic conductivities, mapped to a 0.7 mm voxel grid; the surrogates inherit these assumptions, none of the approaches is validated against measured fields, errors below the voxel size describe agreement with the mapped fields, and the targeting analysis measured agreement with the FEM optimum, not a physiological outcome. Second, all head models come from one dataset of healthy young adults [39], one coil was simulated, and the linear model was tested at two targets. At the DLPFC, it needed more simulations for errors below 1% and leveled off at 0.1–0.7%, and the number of simulations predicted from the primary fields was too low for 1% in two of five subjects, so the leave-one-out error remains the criterion for stopping. Finally, the network was trained for one target and coil, and on magnitudes only, because vector fields were stored for ten subjects; it has to be retrained for other targets or coils, and its transfer to other populations was not tested.

In conclusion, a few dozen subject-specific FEM simulations are sufficient to accurately reconstruct the TMS-induced E-field within the investigated motor mapping region, without the need for network pretraining. A neural network pretrained for the target region predicts the field before the first simulation, and as a prior of the linear model it further reduces the number of subject-specific simulations required to achieve sub-millimeter hotspot localization relative to the FEM reference. These complementary approaches provide a basis for rapid subject-specific E-field estimation in closed-loop TMS mapping and highlight the conditions under which learned anatomical priors add value to physically motivated models.

## Data and Code Availability

The head models are publicly available [39]. The code, including the simulation, linear-model and training scripts, the coil-placement grid, the ROI definition, the subject partition and per-subject test sets, will be made publicly available at https://github.com/david-schu/tms-efield-surrogate upon publication. All results reported in the paper (metrics per subject and test placement, including the second target region and its recorded predictions) and the weights of the five trained networks are archived on Zenodo (https://doi.org/10.5281/zenodo.24830995). The simulated E-fields (about 42 GB per subject, 4.2 TB in total) are not distributed but can be regenerated from the public head models with the provided scripts.

## Declaration of Generative AI Use

During the preparation of this manuscript, the authors used Claude (Anthropic; model Claude Opus 5.5) to check and help redraft the text, to correct grammar and spelling, and to assist with writing analysis code. The authors reviewed and edited all output and take full responsibility for the content of the publication.

## Declaration of Competing Interests

The authors declare no competing interests.

## Acknowledgments

The authors thank Henry Frey for his contributions to the project through his Bachelor’s thesis, including the initial development and implementation of the computational framework. Data were provided by the Human Connectome Project, WU-Minn Consortium (Principal Investigators: David Van Essen and Kamil Ugurbil; 1U54MH091657), funded by the 16 NIH Institutes and Centers that support the NIH Blueprint for Neuroscience Research, and by the McDonnell Center for Systems Neuroscience at Washington University. The study was supported by Federal Ministry of Education and Research, Germany (BMBF, 01GQ2205A). This work is part of BrainLinks-BrainTools which is funded by the Federal Ministry of Economics, Science and Arts of Baden-Württemberg within the sustainability program for projects of the excellence initiative II. The authors acknowledge support by the state of Baden-Württemberg through bwHPC and the German Research Foundation (DFG) through grant INST 35/1597-1 FUGG.

## Author Contributions

Conceptualization: DLS, with the help of ZT; Data curation: DLS; Formal analysis: DLS; Funding acquisition: AV and JB; Investigation: DLS ; Methodology: DLS; Project administration: DLS and ZT; Software: DLS; Supervision: JB and AV; Resources: AV and JB; Visualization: DLS; Writing - original draft: DLS with the contribution of all authors. Writing - review & editing: all authors.

## Supplementary Material

### S1 Placement Selection, Regularization and Hybrid Fit

For farthest point sampling, distances were computed in the space of coil position and orientation, with orientation *α* encoded as 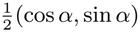, which respects its periodicity, and positions scaled to [0, 1]. The regularization *λ* of the linear model was chosen from 57 log-spaced values (10^−12^ to 10^2^ times tr(*K*)*/n*) by the closed-form leave-one-out error, *Ŷ*_−*j*_ = *Y*_*j*_ − (*Y*_*j*_ − (*HY*)_*j*_)*/*(1 − *H*_*jj*_) with *H* = *K*(*K* + *λI*)^−1^, which is also used for the stopping rule (Eq. 4); all computations were done in double precision. For the hybrid (Eq. 8) and a given *λ*, the coefficients and the prior weight are

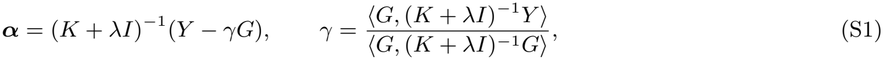

where *G* stacks the network fields of the *n* simulated placements; *γ* is the generalized least-squares weight for which the scaled network field agrees best with the simulations, and *λ* was selected from the same grid by the leave-one-out error of the residual fit. With a magnitude-only network, the prior would have to be oriented along the primary field.

### S2 Network Architecture

The anatomy branch of the linear-operator network, a three-dimensional U-Net on **s**, computes feature maps **g**_*k*_(**s**) at every resolution *k* of its encoder and decoder. The operator branch has the same layout but processes **a** with convolutions *W*_*k*_ without bias, normalization or activation; after every convolution, its features are multiplied voxel- and channel-wise by a gate computed from the anatomy features at the same resolution,

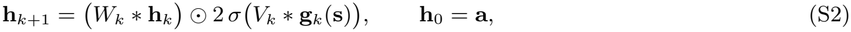

where *V*_*k*_ are 1 × 1 × 1 convolutions and the logistic function *σ* bounds each gate to the range 0–2, which keeps the unnormalized operator branch numerically stable. The output features **h**_*K*_ enter Eq. 6.

**Figure S1:**
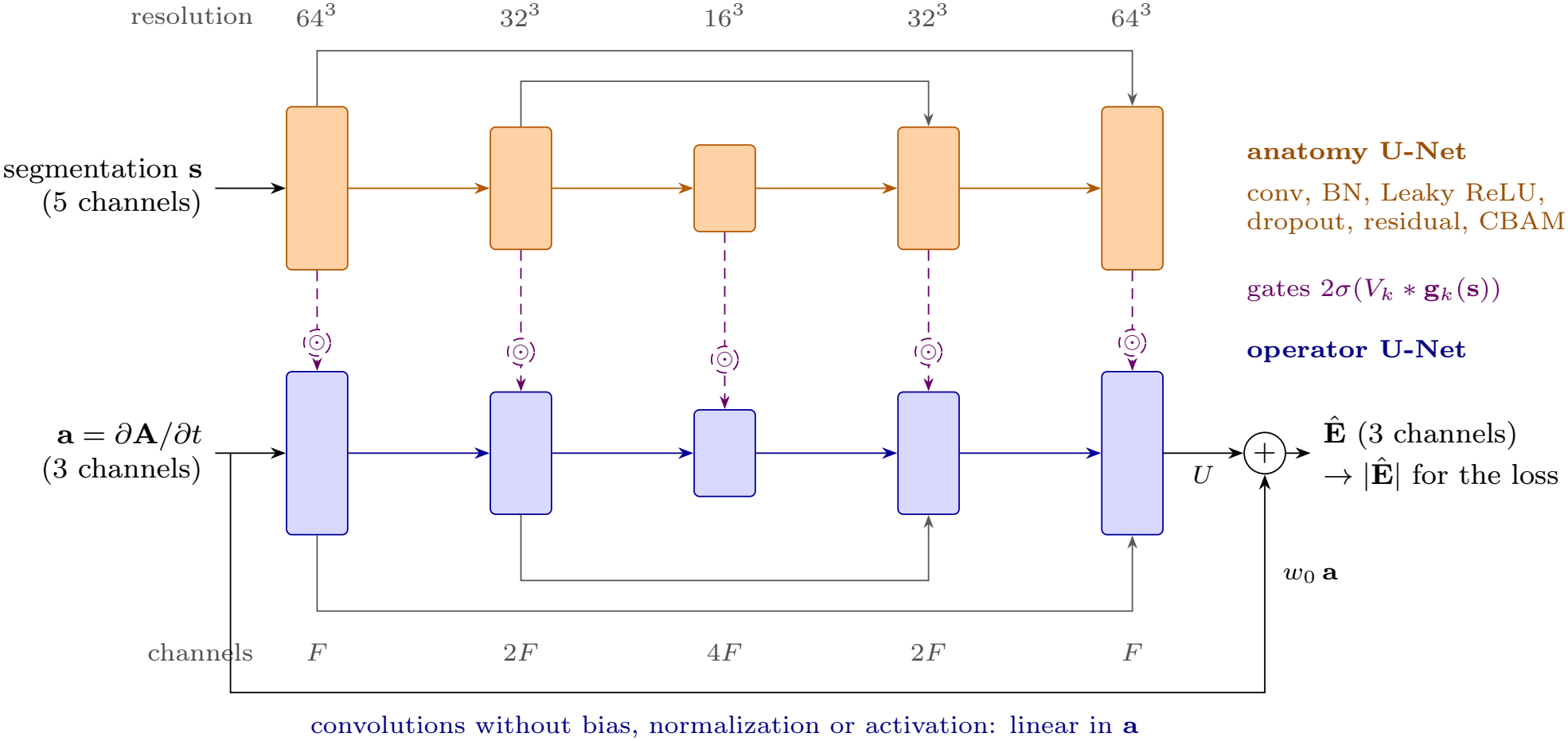
Linear-operator network with the selected *L* = 2 levels. The anatomy U-Net (orange; strided convolutions, residual blocks and CBAM with batch normalization, Leaky ReLU and dropout; skip connections from encoder to decoder) computes features **g**_*k*_(**s**) at every resolution. The operator U-Net (blue) has the same layout but consists only of convolutions without bias, normalization or activation; after every convolution its features are multiplied by the gate 2*σ*(*V*_*k*_ ∗ **g**_*k*_(**s**)) (Eq. S2). The output is 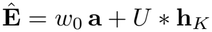 (Eq. 6), exactly linear in **a** for a given head; its magnitude enters the loss (Eq. 7). For comparison, the dual-stream U-Net encoded segmentation and *∂***A***/∂t* separately with the same blocks, fused them at the bottleneck by a gate computed from the segmentation features, and decoded with skip connections from the segmentation encoder only.

The anatomy branch is built from standard blocks: residual blocks [48], convolutional block attention [49], batch normalization, Leaky ReLU and dropout. The operator branch is computed in single precision even under mixed-precision training, because it is not normalized. The gates were initialized to 1, *U* to zero and *w*_0_ to − 1, so that training starts from the negative primary field.

### S3 Hyperparameter Search

The search used the CMA-ES sampler of Optuna [50] with asynchronous successive halving (ASHA; grace period 5 epochs, reduction factor 3 [51]) in Ray Tune, with 24 trials of at most 50 epochs. Each trial was trained on the first 30 training subjects with 500 FPS-selected placements per subject and evaluated on the 15 validation subjects with the same selection; the configuration with the lowest validation loss was used.

For the linear-operator network, the search completed 24 trials; one diverged at a high learning rate. The selected configuration (Table S1) reaches a relative error of 7.2%, *d*_CoG_ = 1.19 mm and a hotspot IoU of 0.835 on the validation subjects. The optimum is flat: the next six configurations, with two or three levels and learning rates of 4.5 · 10^−4^ to 3.1 · 10^−3^, reach 7.2–7.6%, so the result does not hinge on a precise choice of hyperparameters. Networks with four levels performed worse (7.4–9.3%). For the dual-stream U-Net (Section 2.5), the search completed 40 trials in 53 GPU hours. ASHA stopped 23 trials after 5 epochs and 7 after 15 epochs; the remaining trials ran until early stopping or the epoch limit. The validation loss of the trials ranged from 0.0031 to 0.139 (median 0.013). The selected configuration (Table S1) reached a validation loss of 0.0031, a relative error of 7.6%, *d*_CoG_ = 1.82 mm and a hotspot IoU of 0.82 on the validation subjects; the next nine configurations reached validation losses of 0.0039–0.0049 (relative error 8.4–9.4%). Trials with dropout rates above 0.4 reached relative errors of 17–41%, and one trial with a learning rate of 7.3 · 10^−3^ diverged to a nearly constant prediction.

**Table S1:** Hyperparameter search ranges and the selected configurations of the linear-operator network and, for comparison, of the dual-stream U-Net.

| **Hyperparameter** | **Search range** | **Linear operator** | **Dual stream** |
|---|---|---|---|
| Learning rate | 10<sup>−5</sup> – 10<sup>−2</sup> (log) | 4.5 × 10<sup>−4</sup> | 5.2 × 10<sup>−4</sup> |
| Base feature maps *F* | {16, 32} | 32 | 32 |
| Levels *L* | {2, 3, 4} | 2 | 4 |
| Dropout rate | 0 – 0.5 | 0.36 | 0.042 |
| Loss | – | relative (Eq. 7) | MSE |
| Effective batch size | – | 64 | 64 |
| Maximum epochs | – | 50 | 50 |
| ASHA grace period / reduction factor | – | 5 epochs / 3 | 5 epochs / 3 |

### S4 Training Data, Model Choice and Training

Each subject contributes 10,635 placements, but their fields span only about 30 dimensions at 0.1% error (Section 3.1, Fig. S3), so the network sees far fewer independent examples of the head-dependent operator than placements. Accordingly, more placements per subject did not help: a conventional dual-stream U-Net (separate encoders for **s** and **a**, gated fusion at the bottleneck; Fig. S1) trained on all placements of the 70 training subjects (744,450 samples; five seeds, stopped after 4–10 epochs) reached a validation relative error of 7.5–8.2%, no lower than with 500 placements of 30 subjects in its own hyperparameter search (7.6%). We therefore trained on 500 FPS-selected placements per subject (35,000 samples from the 70 training subjects; 7,500 from the validation subjects for early stopping). With these data, the loss mattered more than the architecture. In pilot runs with the hyperparameters selected for the dual-stream U-Net, the loss of Eq. 7 lowered the validation relative error of the dual-stream U-Net to 6.8% and that of the linear-operator network to 6.9%, compared with 7.5% for the dual-stream U-Net trained with the mean squared error on all placements (linear-operator network lower in 14 of 15 validation subjects, Wilcoxon *p* = 0.005; *d*_CoG_ 1.20 vs. 1.34 mm). At equal accuracy, we chose the linear-operator network because it is exactly linear in **a**, like the field it approximates and like the linear model, and because it returns the field vector that the hybrid uses as prior (Section 2.6); it also reached its best validation error after 3 instead of 21 epochs. The choice was made before any evaluation on test subjects.

Training used gradient-norm clipping at 1 (applied to unscaled gradients). The learning rate was halved when the validation loss had not improved for 3 epochs (minimum 10^−7^). Training stopped after at most 50 epochs or when the validation loss had not improved by at least 0.1% for 10 epochs; the checkpoint with the lowest validation loss was kept. The five seeds started from independent random initializations, ran for 48–50 epochs and reached their lowest validation loss after 38–47 epochs.

### S5 Fine-Tuning

Fine-tuning used AdamW at half the base learning rate and batch size 16. For *n* ≥ 50, *n*_val_ = max(5, 0.1 *n*) of the *n* simulations were drawn at random and used only for early stopping; training ran for at most 100 epochs with the same learning-rate schedule as the base model and early stopping (patience 12 epochs, minimum relative improvement 0.1%), and the checkpoint with the lowest validation loss was evaluated. For *n <* 50, no placements were held out; the network was trained for a fixed 100 epochs with a constant learning rate, and the final weights were evaluated.

**Table S2:** Fine-tuning of the reference network on the subject’s *n* simulations (magnitude), on the fixed test placements of the 15 test subjects; *n* = 0: zero-shot reference model. One fine-tuning run per subject and budget; mean ± SD across subjects; training time: mean (range) in minutes on one NVIDIA A100 (40 GB), over the five subjects fine-tuned on this GPU. The cluster ran the other subjects on an NVIDIA A40 (subjects 1–3 and 11; 1.4–1.7 times longer) or H200 (subjects 6, 7, 10, 12, 14 and 15; about 0.7 times as long); the GPU affects only the training time.

| *n* | **RE (%)** | *d*<sub>CoG</sub> **(mm)** | *d*<sub>peak</sub> **(mm)** | **Hotspot IoU** | **Training (min)** |
|---|---|---|---|---|---|
| 0 | 6.03 ± 0.85 | 1.06 ± 0.32 | 3.70 ± 1.20 | 0.854 ± 0.026 | – |
| 5 | 4.27 ± 0.95 | 0.59 ± 0.15 | 2.57 ± 1.12 | 0.904 ± 0.011 | 0.8 (0.8–0.8) |
| 10 | 2.98 ± 0.20 | 0.33 ± 0.06 | 2.34 ± 1.17 | 0.925 ± 0.009 | 1.2 (1.2–1.3) |
| 20 | 3.07 ± 0.51 | 0.34 ± 0.07 | 2.18 ± 0.99 | 0.928 ± 0.010 | 2.1 (2.0–2.1) |
| 50 | 2.36 ± 0.12 | 0.20 ± 0.03 | 2.14 ± 1.08 | 0.935 ± 0.008 | 1.6 (1.2–1.8) |
| 100 | 2.13 ± 0.12 | 0.17 ± 0.03 | 1.96 ± 0.88 | 0.941 ± 0.007 | 2.6 (2.3–3.2) |

### S6 Results per Subject

**Figure S2:**
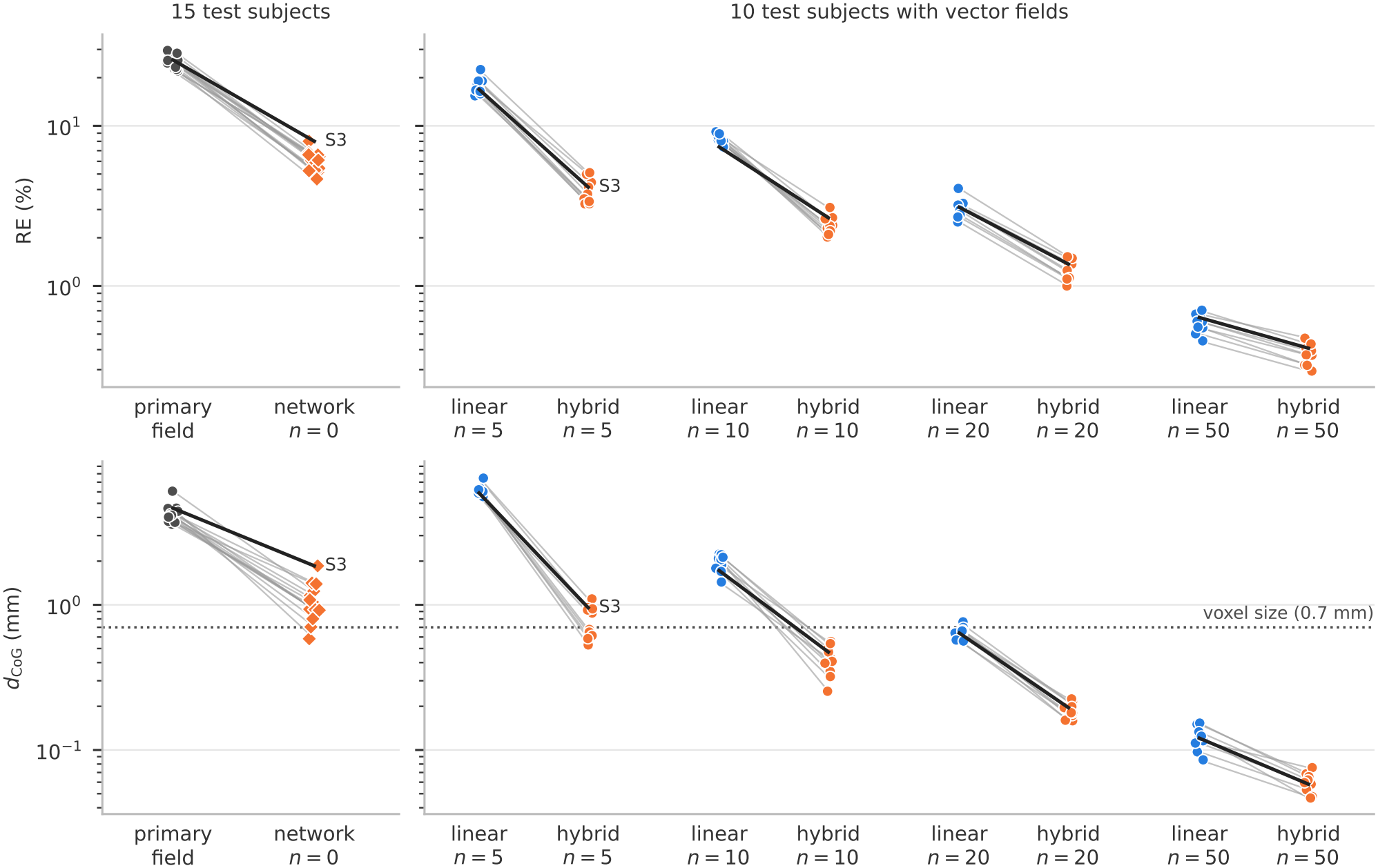
Results per test subject. Relative error (top) and hotspot center-of-gravity distance (bottom; dotted: voxel size), metrics averaged over the test placements of each subject. Left: primary field and network without simulations of the subject (*n* = 0, reference model) on the 15 test subjects. Right: linear model and hybrid with *n* = 5, 10, 20 and 50 simulations on the ten test subjects with vector fields. Lines connect the same subject. The network is more accurate than the primary field in all 15 subjects, and the hybrid more accurate than the linear model in all ten subjects at every *n* shown. Highlighted: subject 3, which has the largest zero-shot error (RE 8.0%, *d*_CoG_ = 1.9 mm); with simulations, its errors lie within the range of the other subjects. Logarithmic axes.

### S7 Angular Error by Field Strength

**Table S3:** Median angular error (°, Eq. 12) in bins of the relative field strength |**E**_*i*_| */* max_*j*_ |**E**_*j*_| of the reference field, per method and number of simulations *n*; network: zero-shot prediction of the reference model. Mean ± SD across the ten test subjects with vector fields. For every method, the error is largest where the field is weak and smallest in the hotspot.

|  | **0.05–0.25** | **0.25–0.5** | **0.5–0.75** | **0.75–1** | **All** |
|---|---|---|---|---|---|
| Primary field | 22.8 ± 2.1 | 15.6 ± 1.4 | 11.1 ± 0.8 | 9.2 ± 0.8 | 17.5 ± 1.9 |
| Network (*n* = 0) | 27.1 ± 2.3 | 19.2 ± 2.2 | 13.1 ± 1.7 | 10.4 ± 1.8 | 21.4 ± 2.6 |
| Linear model, *n* = 5 | 7.9 ± 2.1 | 6.7 ± 1.4 | 6.8 ± 1.2 | 6.2 ± 1.1 | 7.2 ± 1.6 |
| Linear model, *n* = 10 | 4.1 ± 0.4 | 2.7 ± 0.4 | 2.4 ± 0.5 | 2.1 ± 0.5 | 3.1 ± 0.3 |
| Linear model, *n* = 20 | 1.76 ± 0.19 | 1.08 ± 0.14 | 0.84 ± 0.11 | 0.71 ± 0.11 | 1.28 ± 0.16 |
| Linear model, *n* = 50 | 0.37 ± 0.06 | 0.20 ± 0.03 | 0.14 ± 0.02 | 0.11 ± 0.02 | 0.25 ± 0.04 |
| Hybrid, *n* = 5 | 5.1 ± 0.8 | 3.7 ± 0.5 | 3.3 ± 0.4 | 3.0 ± 0.5 | 4.1 ± 0.6 |
| Hybrid, *n* = 10 | 2.8 ± 0.2 | 1.75 ± 0.14 | 1.52 ± 0.22 | 1.40 ± 0.25 | 2.09 ± 0.19 |
| Hybrid, *n* = 20 | 1.17 ± 0.10 | 0.72 ± 0.06 | 0.59 ± 0.04 | 0.53 ± 0.06 | 0.86 ± 0.09 |

### S8 Distance Between Test and Simulated Placements

**Table S4:** Distance between the test placements and the *n* simulated placements (median over test placements, mean ± SD across the 15 test subjects). Nearest within ± 24°: nearest simulated placement with an orientation differing by at most one grid step. Close: fraction of test placements with a simulated placement at most 2 mm and 24° away.

| ***n*** | **Nearest (mm)** | **Nearest within** ±24° **(mm)** | **Close (%)** |
|---|---|---|---|
| 5 | 12.5 ± 0.2 | 29.8 ± 0.4 | 0.4 |
| 10 | 10.1 ± 0.1 | 22.0 ± 0.3 | 0.8 |
| 20 | 7.0 ± 0.5 | 14.1 ± 0.3 | 1.8 |
| 50 | 4.5 ± 0.0 | 8.7 ± 0.2 | 4.9 |
| 100 | 2.8 ± 0.0 | 5.9 ± 0.1 | 10.9 |
| 250 | 2.0 ± 0.0 | 4.0 ± 0.0 | 26.8 |
| 500 | 2.0 ± 0.0 | 2.8 ± 0.0 | 46.4 |

### S9 Dimension of the Fields

For each of the ten test subjects with vector fields, let **y**_*p*_ be the E-field vectors in GM and **x**_*p*_ the primary field in the 44.8 mm cube of placement *p* = 1, …, 10,635, and let *λ*_1_ ≥ *λ*_2_ ≥ … be the eigenvalues of the matrix of inner products *G*_*pq*_ = **y**_*p*_^⊤^**y**_*q*_. By the Eckart–Young theorem, the smallest relative error (Eq. 10 for the vector field, pooled over placements) with which the fields of all placements can be represented by *n* basis fields is

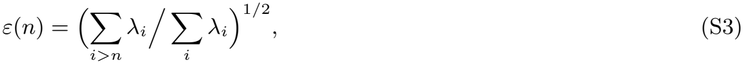

and we call the smallest *n* with *ε*(*n*) ≤ *ε* the effective dimension at error *ε*. The same was computed for the primary fields from *K*_*pq*_ = **x**^⊤^_*p*_ **x**_*q*_, and for the E-fields of the placements within 10, 15, 20 and 30 mm of the grid center. Any prediction that is a linear combination of *n* simulated fields uses at most *n* basis fields, so *ε*(*n*) bounds its error over all placements. To separate the choice of the simulated placements from the model, we also computed, for the FPS-selected simulations of each budget, the best combination of the simulated fields, i.e., the orthogonal projection of each test field onto their span, and the error of the linear model (Eq. 3, regularization as selected by leave-one-out), both from the same matrices and on the fixed test placements.

Without regularization, the linear model predicts the E-field of the orthogonal projection of **x** onto the span of the simulated primary fields, because the field is linear in **x**; its error is the E-field of the part of **x** that the simulated primary fields do not represent. The number of simulations it needs is therefore set by the dimension of the primary fields, not of the E-fields. Figure S3 shows that the simulated placements nearly reach the bound, whereas the linear model follows the primary fields.

**Figure S3:**
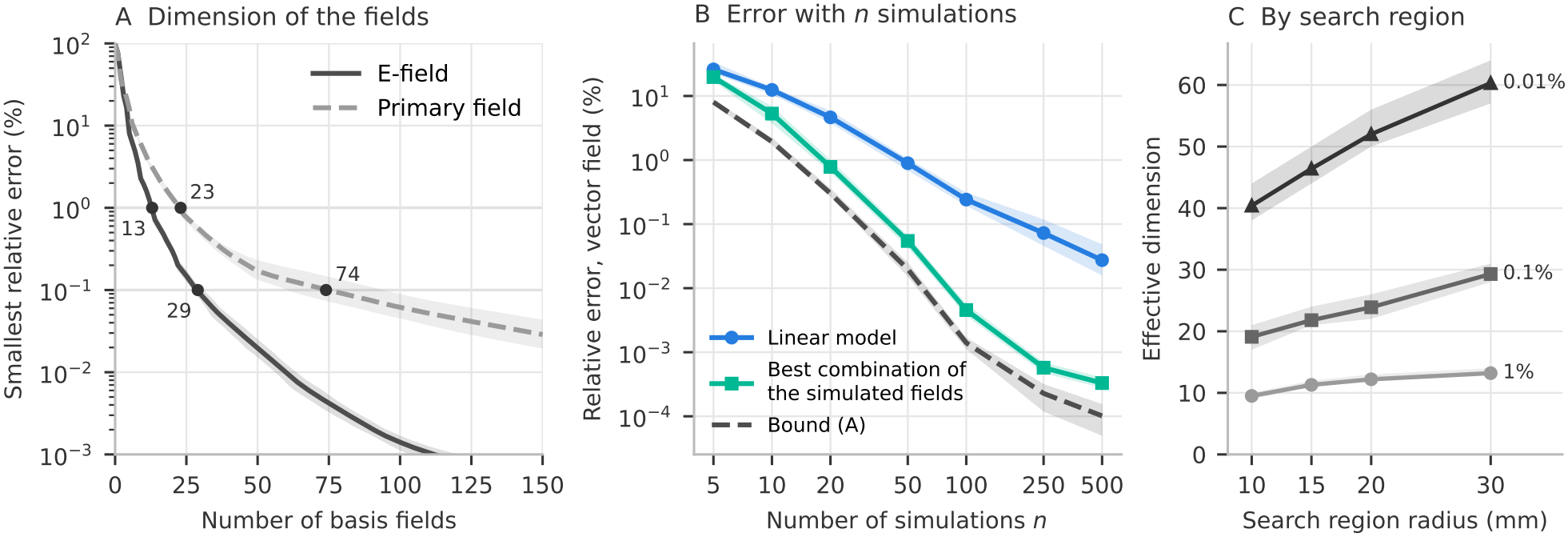
Dimension of the fields. (A) Smallest relative error with which the fields of all 10,635 placements of a subject can be represented by a given number of basis fields, for the E-field vectors in GM (solid) and the primary fields (dashed); dots: effective dimension at 1% and 0.1% (median across subjects). (B) Relative error of the vector field on the test placements with *n* simulations: linear model, best combination of the same *n* simulated fields, and the bound of panel A. (C) Effective dimension of the E-fields at 1%, 0.1% and 0.01% error for the placements within a given radius of the grid center. Mean (lines) and range (bands) across the ten test subjects with vector fields. Errors here are of the field vector and pooled over placements; the magnitude error of a prediction, as in Table 1, is at most its vector error.

### S10 Second Target Region

Supplementary Figure S4 compares the linear model at the DLPFC with M1 for the same pure FPS budgets, and Table S5 lists the predicted numbers of simulations with the errors measured at them. By the decision rule fixed before the evaluation, the prediction was validated for an RE of 3% (target met in all five subjects at the predicted number); for 1% and 0.3%, it could not be tested in all subjects, because the predicted number exceeded the 300 simulated placements in one and three subjects, respectively.

**Figure S4:**
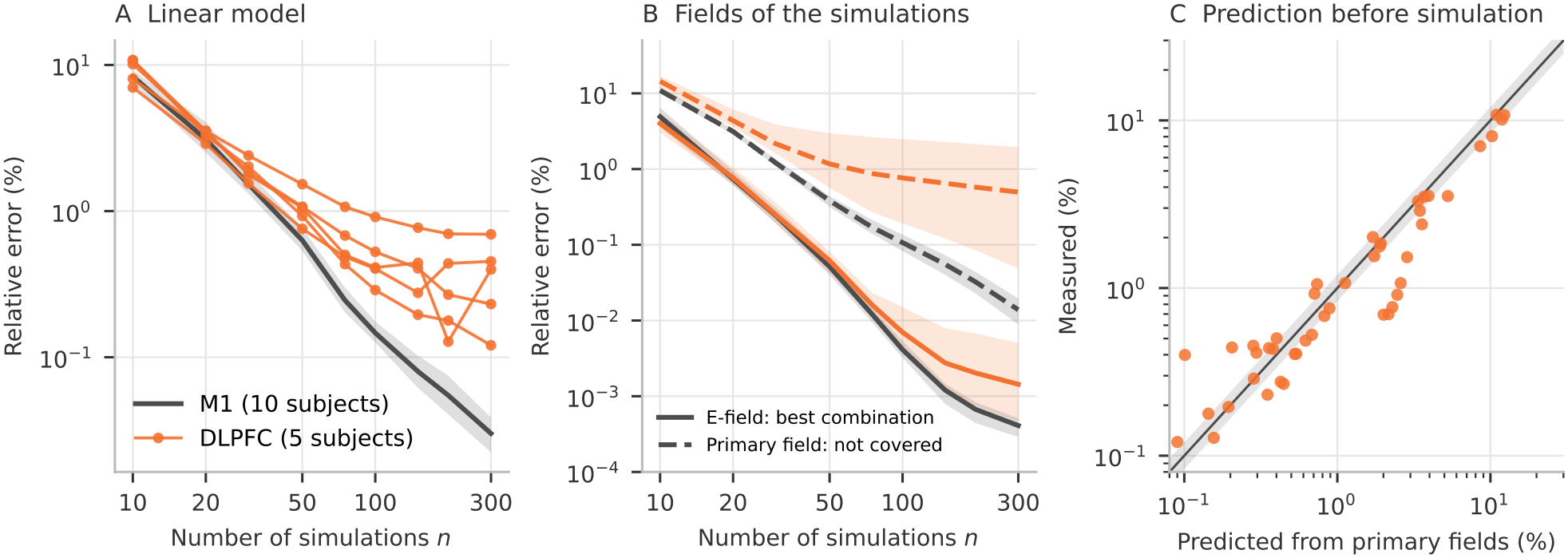
Second target region. (A) Relative error of the linear model vs number of simulations (pure FPS budgets) at M1 (ten subjects with vector fields; mean and range) and the DLPFC (five further subjects, one line each). (B) Best combination of the simulated E-fields (solid) and part of the test primary fields not covered by the simulated ones (dashed, Eq. 5), mean and range per target; errors of the field vector, mean over test placements. (C) Relative error predicted from the primary fields alone (relation calibrated at M1, recorded before the evaluation) vs measured, DLPFC subjects and budgets *n* = 10–300; line: identity, band: ±1 SD of the M1 calibration.

**Table S5:** Predicted number of simulations *n*_pred_ for a target RE (from the primary fields, recorded before the evaluation) and the RE measured at it, per DLPFC subject. –: prediction beyond the 300 simulated placements.

|  | **RE ≤ 3%** |  | **RE ≤ 1%** |  | **RE ≤ 0.3%** |  |
| **Subject** | *n*<sub>pred</sub> | RE (%) | *n*<sub>pred</sub> | RE (%) | *n*<sub>pred</sub> | RE (%) |
|---|---|---|---|---|---|---|
| 11 | 93 | 1.00 | – | – | – | – |
| 12 | 24 | 2.04 | 54 | 0.68 | – | – |
| 13 | 26 | 2.14 | 73 | 0.69 | – | – |
| 14 | 24 | 2.64 | 47 | 1.04 | 115 | 0.25 |
| 15 | 26 | 2.26 | 48 | 1.10 | 121 | 0.42 |

## Notes

https://github.com/david-schu/tms-efield-surrogate

https://doi.org/10.5281/zenodo.24830995

### Competing Interest Statement

The authors have declared no competing interest.

